# CxxC-CUT&Tag tracks unmethylated CpG islands and enables detection of transcription factor footprints in CpG-rich regions

**DOI:** 10.64898/2026.12.22.776230

**Authors:** Omid Fotouhi, Simon J Elsässer

## Abstract

CpG islands are CpG-rich DNA regions associated with many mammalian promoters, where they serve as hubs for cis-regulation of gene activity. Here, we present a KDM2B-CxxC-based CUT&Tag footprinting method (CxxC-CUT&Tag) that targets Tn5 to CpG-rich chromatin and uses insertion patterns to infer transcription factor occupancy. In human HEK293T and mouse embryonic stem cells (mESC), CxxC-CUT&Tag reproducibly identifies unmethylated CpG islands, and its signal is inversely associated with published bisulfite sequencing methylation measurements. Regional CxxC-CUT&Tag signal reflects CpG content, unmethylated state and accessibility, providing a stronger focal enrichment than ATAC-seq for CpG islands. CxxC-CUT&Tag further supports footprinting of transcription factors with CpG-rich binding motifs. MAX footprint scores in HEK293T overlap and positively correlated with published MAX ChIP-seq peaks. In mESC, CxxC-CUT&Tag revealed early differences in TF occupancy upon exit from pluripotency: after four days of LIF/2i withdrawal, pluripotency-associated Pou5f1, Sox2 and Esrrb footprints were reduced within many CxxC-targeted regions, while Myod1-type E-box motif footprints increased in others. These results establish CxxC-CUT&Tag as useful method for mapping unmethylated CpG islands with high specificity, well-suited for inferring transcription factor occupancy from Tn5 integration footprints.

## Introduction

CpG-rich regulatory regions provide an important setting for transcription factor binding and gene regulation. Their activity depends on the interplay between DNA sequence, chromatin organization and protein occupancy. Assays that resolve local protein protection within these regions can therefore complement measurements of regional chromatin enrichment.

ATAC-seq and related Tn5-based approaches profile accessible chromatin through transposase insertion patterns [1]. In addition to identifying enriched regions, these patterns can reveal local depletion of insertions at occupied motifs, commonly termed transcription factor footprints. Computational methods such as TOBIAS correct for Tn5 sequence bias and use motif-centered insertion patterns to infer occupancy [2]. The quality of footprinting predictions crucially relies on deep coverage of the examined regions, since a multitude of independent tagmentation events over the same region are crucial in determining the protected regions [2–4].

CUT&Tag couples targeted binding to local Tn5-mediated library generation [5]. Replacing antibody-directed recruitment with a DNA-binding domain provides a route to enrich a sequence-defined subset of chromatin. The CxxC zinc finger of KDM2B recognizes unmethylated CpG dinucleotides [6,7], making it a suitable targeting module for tracking unmethylated CpG-rich regions.

Recently, Hu et al. [8] reported Tn5 fusions with methyl-binder domains for methylation profiling (CmeCUT&Tag), as well as a MLL1-CXXC construct for targeting unmethylated CpGs (unCmeCUT&Tag). Thus, neither MBD2- nor CxxC-directed Tn5 targeting reported here introduces a new assay principle. However, our method differs in the choice of CxxC domain, overcoming reported stability issues with CXXC-MLL1 that was reported to require immediate use after purification: We employ a 151 amino-acid CxxC-PHD domain from KDM2B and demonstrate robust performance of the CxxC-Tn5 based CUT&Tag workflow across different cell lines and conditions. We compare regional targeting with a MBD2-Tn5, CpG-island annotations and published chromatin datasets.

We then examine whether CxxC-directed insertion patterns support transcription factor footprinting in human cells and during early mouse embryonic stem cell (mESC) differentiation. The assay enriches CpG-rich regions, facilitating an unbiased genome-wide view of transcription factor binding at CpG islands through increased read-depth.

Our central question is whether local footprints can change within regions that retain broad CxxC-CUT&Tag enrichment. We show that MAX-motif footprints are associated with independent ChIP-seq signal in human cells and that pluripotency-associated motif footprints change after LIF/2i withdrawal in mESCs.

## Results

### Reproducible CpG-rich chromatin targeting with KDM2B-CxxC–Tn5

We generated a fusion of the 151 amino-acid human KDM2B CxxC-PHD domain (UniProt Q8NHM5, aa 600-750, as described in [7]) to Tn5 by replacing protein A in the pA-Tn5 backbone. A fusion containing the 69 amino-acid methyl-CpG-binding domain of human MBD2 (UniProt Q9UBB5, aa 145-213) was generated accordingly. We followed an established CUT&Tag protocol [5] in HEK293T cells, incubating the permeabilized cells with CxxC-Tn5 in either 150 mM NaCl (low salt) or 300 mM NaCl (high salt), or with MBD-Tn5 in 300 mM NaCl (high salt). Biological replicate CxxC-CUT&Tag library pairs were highly concordant at CpG islands (Pearson r = 0.93 and 0.85 at low and high salt, respectively). Replicate-mean signals also correlated between salt conditions (r = 0.82; Supplementary Fig. S1). Since the low-salt condition showed a broader signal range spanning to lower enrichments compared high-salt, we used the low-salt condition for subsequent experiments.

Both fusion proteins produced localized enrichment at CpG-rich regions (Fig. 1a). Reproducible CxxC-CUT&Tag peaks numbered 8,223 at low salt and 2,212 at high salt, with high-salt peaks largely forming a subset of low-salt peaks (Fig. 1b, top). MBD-CUT&Tag yielded 1,159 peaks. Most peaks overlapped CpG islands (94% for low-salt CxxC-CUT&Tag and 77% for MBD-CUT&Tag), and 99% of high-salt CxxC-CUT&Tag peaks overlapped the low-salt set (Fig. 1b, top and middle). Only 58 (5%) of MBD-CUT&Tag peaks overlapped a CxxC-CUT&Tag peak (Fig. 1b, middle), in line with the known bimodal lo/high methylation state of CpG islands with few CpGs showing intermediate methylation. Of the low-salt CxxC-CUT&Tag peaks, 95% overlapped at least one 4DN ATAC-seq optimal peak [9], whereas only 10% of the MBD-CUT&Tag peaks overlapped ATAC-seq peaks (Fig. 1b, bottom). Using the CxxC/MBD signal as a proxy for methylation status for the 27,946 CpG islands, we identified 12,020 ‘unmethylated’ (CxxC>>MBD), 4,339 ‘methylated’ (MBD>>CxxC) and 1,111 mixed (both MBD and CxxC signal) CpG islands (Fig. 1c, left). Using Reduced-Representation Bisulfite Sequencing (RRBS) [10] as a ground truth. The CxxC/MBD signal detected ∼75% of unmethylated (<30% methylation according to RRBS) CpG islands, whereas only ∼41% of methylated (>70% by RRBS) CpG islands were detected (Supplementary Fig. 1c, left). In summary, where CxxC-Tn5 and/or MBD-Tn5 signal were high, they allowed excellent binary discrimination of the methylation state (Fig. 1c, right), but a fraction of CpG islands were refractory to methylation calling with the Tn5-based methods, potentially related to lower accessibility of these sites (Supplementary Fig. S1), because both domains cannot bind CpG sites in the context of a nucleosome. Consistent with the analyses above, CxxC-CUT&Tag signal overall tracked well with density of unmethylated CpGs and also ATAC-seq signal at CpG islands, whereas MBD-CUT&Tag signal did not coincide with ATAC-seq signal, but also didn’t track well with methylated CpG density (Fig. 1d). In summary, CxxC-CUT&Tag showed exquisite specificity for CpG islands, that was clearly distinctive from ATAC-seq signal. These published ATAC-seq [9] and RRBS [10] data are external HEK293 comparators, not matched measurements of our HEK293T samples.

**Figure 1.**
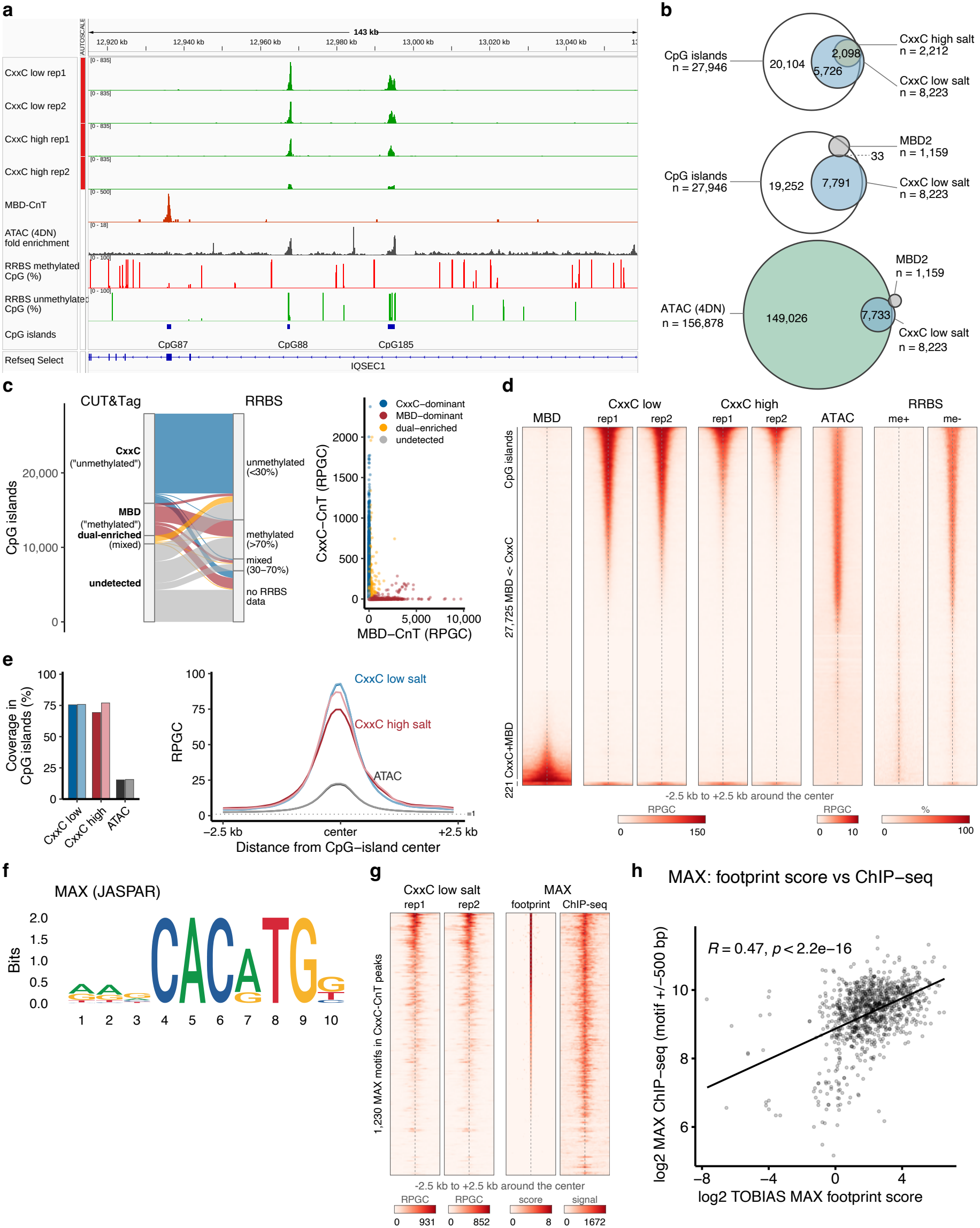
CpG-island targeting and motif-associated footprinting by CxxC-CUT&Tag. (a) Genome-browser view of the IQSEC1 region (hg38) showing low- and high-salt CxxC-CUT&Tag (150 and 300 mM NaCl; two libraries each), MBD2-CUT&Tag, external ATAC-seq and RRBS tracks, and CpG islands. (b) Overlaps of low- and high-salt CxxC peaks with CpG islands (top), and low-salt CxxC and MBD2 peaks with either CpG islands (middle) or 4DN ATAC optimal peaks (bottom). (c) Comparison of CxxC/MBD2 CUT&Tag-derived classes with coverage-weighted RRBS classes (left) and scatter plot of mean island signals (right). RRBS classes were unmethylated (<30%), mixed (30–70%), methylated (>70%). (d) Heatmaps for islands retained in c (±2.5 kb around island centers): MBD2, four CxxC libraries, ATAC-seq fold enrichment and RRBS CpGs split at 50% methylation. All tracks share row order from highest CxxC to highest MBD2 tracks moved to the bottom. (e) Fraction of integrated coverage within CpG islands (left) and average profiles (±2.5 kb; right). Profiles are normalized to 1x Genome Coverage (RPGC, dotted line). (f) JASPAR MAX motif used for CxxC-CUT&Tag footprint analysis. (g) Heatmaps of 1,230 MAX motif sites in CxxC peaks (±2.5 kb), ordered by central footprint score: two low-salt CxxC libraries, TOBIAS footprint scores and external MAX ChIP-seq (GSM8590390). (h) Pearson correlation (R) of log2-transformed mean MAX footprint and MAX ChIP-seq signals across 982 MAX footprints from g) with >0 signal. line, linear regression.

### CxxC-CUT&Tag insertion patterns support MAX-motif footprinting at CpG islands

Tn5-based footprinting provides a unique, unbiased view on genome-wide transcription factor binding. However, many transcription factors provide only a weak footprint, and the quality of footprinting prediction is often hampered by insufficient coverage of the footprints with Tn5 independent integrations. We reasoned that CxxC-CUT&Tag could uniquely facilitate mapping TF binding in CpG islands. Despite the high peak overlap with ATAC-seq, 75% of low-salt CxxC-CUT&Tag coverage was concentrated in CpG islands, compared with 15% for 4DN ATAC-seq (Fig. 1e). Hence, we asked whether CxxC-directed Tn5 insertion patterns retain information about local protein protection. We performed a TOBIAS analysis [2] using JASPAR ChIP-seq-derived motif collection [11]. The MAX E-box motif provided a test case [12] (Fig. 1f), since 1,230 MAX motif sites were located within CxxC-CUT&Tag peaks. TOBIAS called 408 (33%) of these sites bound (Fig. 1g). We compared the TOBIAS footprint scores with published MAX ChIP-seq data from HEK293 cells [13] (Fig. 1g). Across MAX motif sites, the footprint score correlated positively with MAX ChIP-seq signal (Pearson R = 0.47, p < 2.2 × 10−16; Fig. 1h). Together, these data support reproducible targeting of CxxC–Tn5 to CpG islands and the use of its insertion patterns for motif-centered footprint analysis in human cells.

### CxxC-CUT&Tag enrichment in mESCs is distinct from chromatin accessibility and concentrated on CpG islands

Mouse embryonic stem cells provide an in vitro model for pluripotency and early mammalian development. To further explore the utility of CxxC-CUT&Tag, we sought to assess transcription factor binding dynamics during exit from pluripotency. We performed CxxC-CUT&Tag in E14 mESC and compared the signal with published mESC ATAC-seq (GSM4766183) [14], as well as H3K4me3, H3K27ac and KDM2A CUT&Tag profiles generated parallel. KDM2A is a paralog of KDM2B highly expressed in mESC. It is known to be targeted to unmethylated CpG islands by its CxxC domain [6,15]. Browser views illustrate overlapping but also distinct enrichment patterns of ATAC-seq and CxxC CUT&Tag around the Pou5f1 locus (Fig. 2a). Most of the 31,492 mESC CxxC-CUT&Tag peaks overlapped ATAC-seq peaks (90%), whereas only 27% of 114,495 ATAC-seq peaks overlapped CxxC-CUT&Tag peaks. Of annotated CpG islands, 84% contained a CxxC-CUT&Tag peak and 83% an ATAC-seq peak (Fig. 2b), but the fraction of signal at within CpG islands was ∼3 times higher for CxxC-CUT&Tag as for ATAC-seq (Supplementary Fig. S2). Grouping the peak universe into CxxC-only regions, regions with both peak types or CpG islands with neither peak type, and ATAC-only regions showed many accessible sites without a called CxxC-CUT&Tag peak and non-proportional signal strengths at sites with both peak types (Fig. 2c). CxxC-enriched regions were associated with H3K4me3, H3K27ac and high CpG density. KDM2A was also enriched at these regions (Fig. 2d; Supplementary Fig. S2). These co-enrichment patterns place CxxC-CUT&Tag in the context of CpG-rich promoter-associated chromatin.

**Figure 2.**
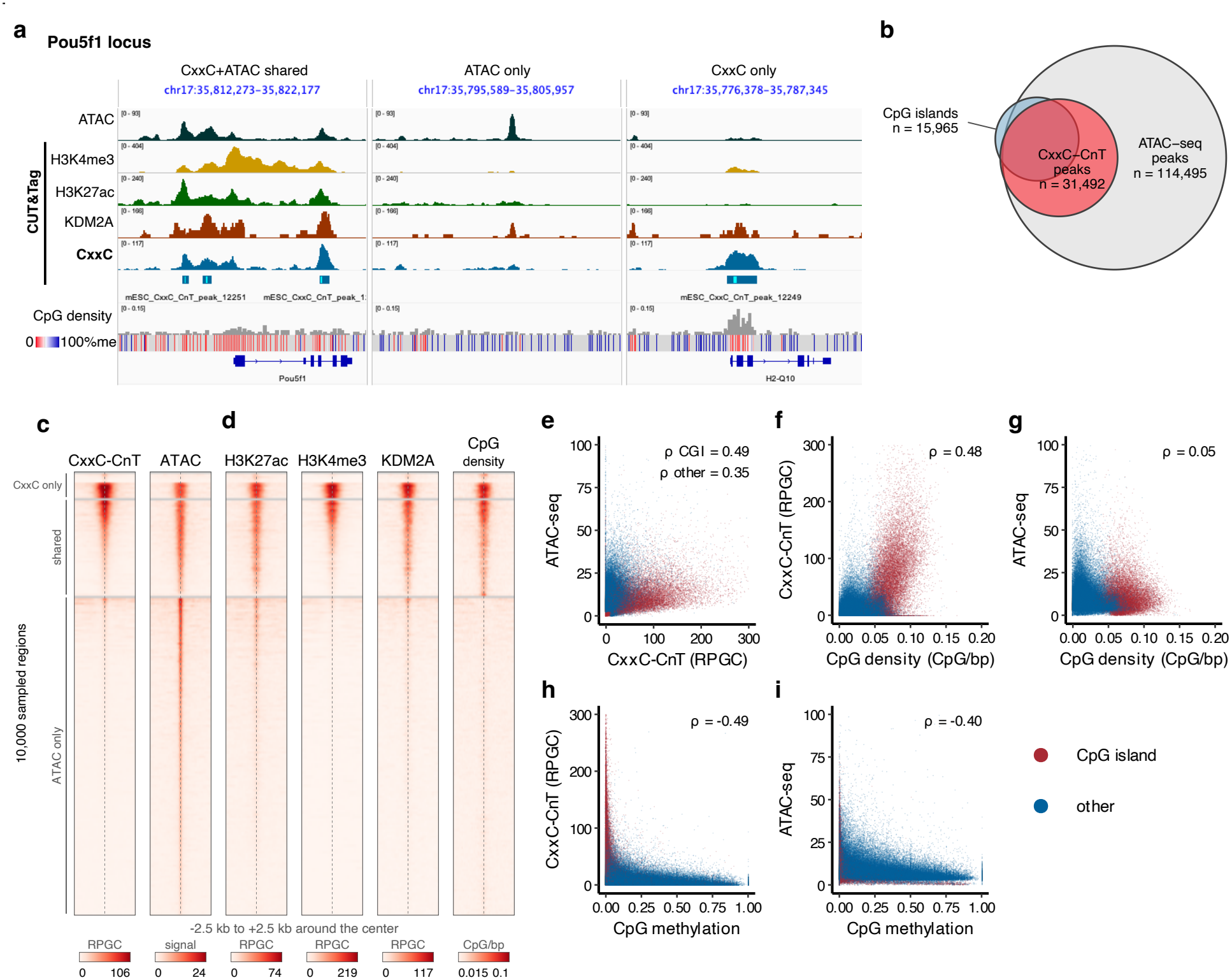
Genomic features associated with CxxC-CUT&Tag enrichment in mouse embryonic stem cells. (a) Genome-browser views of example loci in mESCs (mm39), showing ATAC-seq (GSM4766183), CxxC-CUT&Tag signal and peaks, KDM2A-, H3K4me3- and H3K27ac-CUT&Tag, CpG density, external bisulfite-sequencing CpG methylation (GSM1127953). (b) Overlap of mESC CxxC-CUT&Tag peaks, ATAC-seq peaks and annotated CpG islands. (c, d) Heatmaps of CxxC-CUT&Tag and ATAC-seq (c), and H3K27ac-, H3K4me3- and KDM2A-CUT&Tag and CpG density (d), over the merged union of CxxC peaks, filtered ATAC peaks and CpG islands. Windows span ±2.5 kb around region centers. Rows are grouped by peak membership (labeled at left). All six heatmaps share row order. (e–g) Relationships between CxxC-CUT&Tag and ATAC signal (e), CpG density and CxxC-CUT&Tag (f), and CpG density and ATAC (g), over the region union described in c and d. Points are colored by overlap with annotated CpG islands; axes show the displayed signal ranges. ρ, Spearman correlation (in e, separately for CpG-island and other regions). (h, i) Relationships between reference bisulfite-sequencing CpG methylation and CxxC-CUT&Tag (h) or ATAC signal (i), colored as in e–g.

### CxxC-Tn5 targeting is distinct from accessibility

Transcription factor footprinting by ATAC-seq in dynamic differentiation trajectories can be challenging to interpret since accessibility and hence raw signal often changes concordantly with loss or gain of TF binding. Where loci transition from and open to a closed chromatin state, the loss of accessibility overrides the possibility to follow changes in footprints. Hence, methods that can assess footprinting without strong accessibility bias are desirable. This led us to dissect the relationship of CxxC-CUT&Tag and ATAC-seq in more detail.

We compared CxxC-CUT&Tag, ATAC-seq and CpG density across the union of their peaks and CpG islands: CxxC-CUT&Tag signal correlated moderately with ATAC-seq within CpG islands (Spearman ρ = 0.49) and more weakly outside islands (ρ = 0.35). CxxC-CUT&Tag signal generally associated with weak to medium ATAC signal, whereas regions with highest ATAC-signal showed low CxxC-CUT&Tag signal (Fig. 2e), illustrating that the two readouts report mechanistically distinct chromatin features. As expected, CxxC-CUT&Tag signal correlated with CpG density across the peak universe (ρ = 0.48; Fig. 2f), whereas ATAC-seq signal showed little association with CpG density (ρ = 0.05; Fig. 2g). The association between CpG density and CxxC-CUT&Tag signal persisted after accounting for ATAC-seq signal (partial Spearman ρ = 0.490). In a comparison with published WGBS from E14 mESCs cultured in serum/LIF [16], CxxC-CUT&Tag and ATAC-seq signal both anticorrelated with reference methylation (ρ = −0.49 and −0.40, respectively; Fig. 2h,i). The enrichment pattern is therefore consistent with CpG density dominating CxxC-CUT&Tag signal over accessibility. These comparisons define CxxC-CUT&Tag as a CpG-directed footprinting method that samples a different regulatory subset from ATAC-seq.

### Transcription factor footprints change within broadly maintained CxxC-targeted regions during early differentiation

We wondered if CxxC-CUT&Tag could reveal changes in transcription factor binding when mESC exit pluripotency. We hence applied CxxC-CUT&Tag to mESCs before and four days after withdrawal of LIF/2i. CxxC-CUT&Tag signals were superficially very similar as exemplified in genome browser tracks (Fig. 3a). Peaks called before (31,492) and after withdrawal (40,112) overlapped extensively: 87% of mESC peaks overlapped a peak after four days (Fig. 3b; see also Supplementary Fig. S3). Signal across the union of 44,180 regions correlated between conditions (Spearman ρ = 0.83; Fig. 3c). Using a threshold of |log2FC| × mean RPGC > 100, we called 93 regions with increased and 68 with decreased signal (Fig. 3d). The results indicate broad similarity of relative CxxC targeting, providing a stable baseline for assessing transcription factor footprint dynamics.

**Figure 3.**
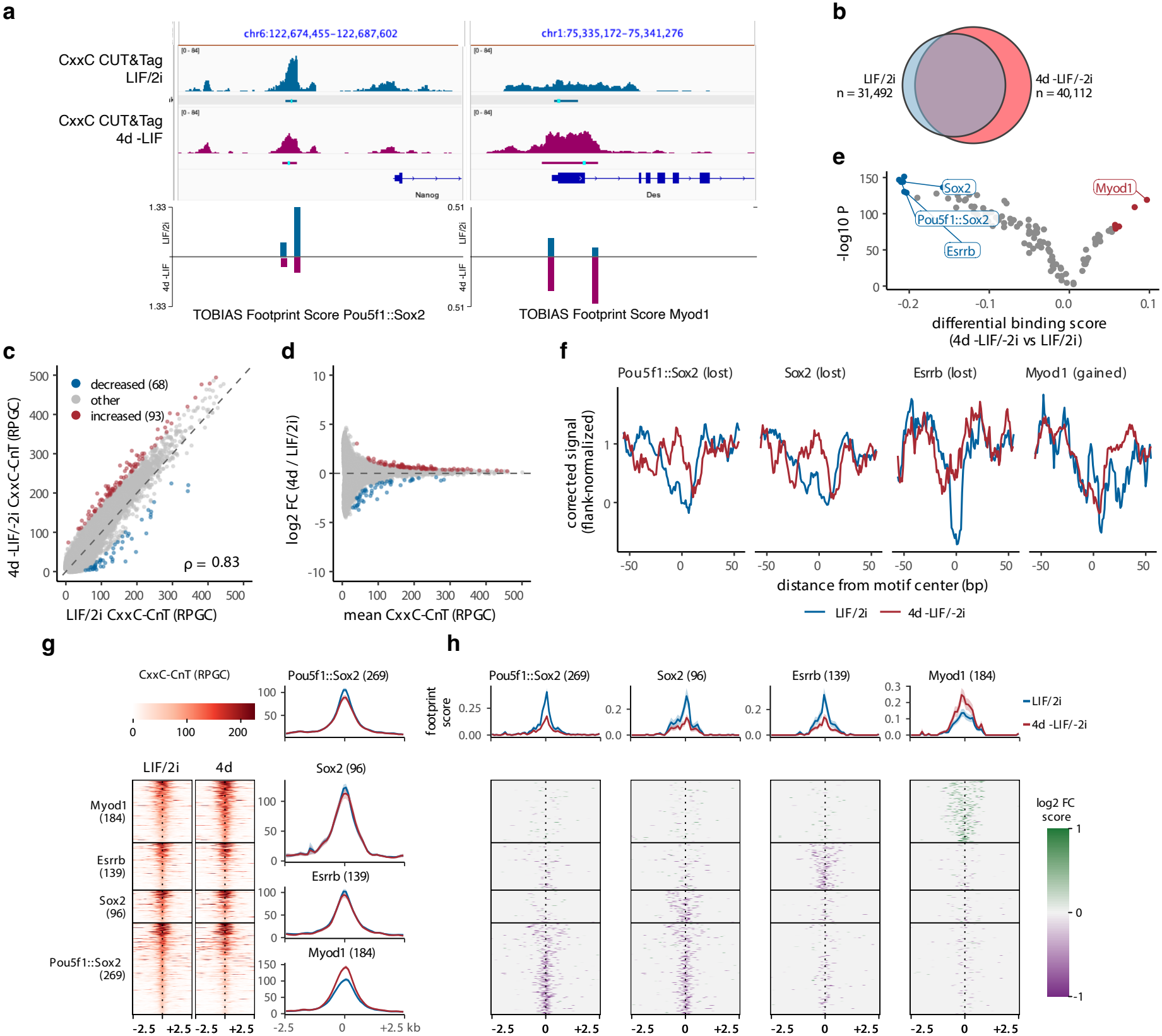
Motif-associated footprint changes during early mESC differentiation. (a) Nanog upstream region and Des promoters showing CxxC signals for mESC grown in LIF/2i and 4 day LIF withdrawal (4d -LIF) on a common scale. Peak calls are shown below each track. TOBIAS Footprint Scores are plotted for LIF/2i (above the line) and 4d -LIF (below the line), showing relative gains and losses of footprints. (b) CxxC peak overlap between conditions. Labels report input peak counts; areas represent merged peak regions. (c,d) CxxC signal across the peak union: condition scatter plot (c; ρ, Spearman correlation) and MA plot (d). Increases and decreases based on a threshold of |log2 fold change| × mean RPGC >100. Dashed lines indicate equality (c) or zero fold change on the log2 scale (d). (e) TOBIAS BINDetect differential binding scores and motif-level P values. Positive scores indicate higher scores at 4d; colors mark loci in the top/bottom 5% tail of the calculated null distribution and/or lowest 5% percentil of nominal P values. (f) Mean bias-corrected signal (±60 bp, smoothed and flank-normalized) at lost Pou5f1::Sox2 (301), Sox2 (308) and Esrrb (195) sites and gained Myod1-type E-box sites (192). Blue, LIF/2i; red, 4d. (g) CxxC heatmaps for both conditions over all 688 merged regions (±2.5 kb), grouped by motif and sorted within groups by LIF/2i signal. Profiles at right use only the assigned group: Pou5f1::Sox2 (269 regions), Sox2 (96), Esrrb (139) or Myod1 motifs (184). (h) Differential footprint scores for each motif across the same 688 regions and row order: log2[(4d score + 0.01)/(LIF/2i score + 0.01)], display capped at ±1. Profiles above show the two conditions using only the assigned motif subset. In g and h, lines are means and ribbons show standard errors across genomic regions (100-bp bins), not biological replicates.

TOBIAS BINDetect analysis of 110 mouse JASPAR motifs [11] identified 13 motifs with altered binding, as determined by differential binding scores and nominal P values (Fig. 3e). Footprint scores were lower after withdrawal at Sox2, Esrrb and composite Pou5f1::Sox2 motifs and higher at the Myod1-type E-box motifs. (Fig. 3e). This is in line with a shift in transcription factor occupancy upon exit from pluripotency.

### Motif-centered protection changes are distinguishable from regional CxxC enrichment

We examined motif sites called bound in mESCs and unbound after four days (301 Pou5f1::Sox2, 308 Sox2 and 195 Esrrb sites), or the reverse (192 Myod1 sites), with the footprint-score difference criterion described in Methods. Aggregate Tn5-bias-corrected signal showed reduced central protection at the selected pluripotency-associated sites after withdrawal and increased protection at the selected Myod1-motif sites (Fig. 3f). At the Nanog locus, the footprint score at the illustrated Pou5f1::Sox2 motif site fell from 1.33 to 0.38. At the Des promoter, the Myod1-motif footprint scores increased 2-3fold (Fig. 3a).

The selected footprint changes mapped to 688 CxxC-CUT&Tag regions, many of which retained strong CxxC-CUT&Tag signal in both conditions (Fig. 3g). Regions associated with lost Pou5f1::Sox2 footprints showed a modest reduction in mean signal (0.83x, paired region-level t-test p = 3.8 × 10−17), whereas regions associated with gained Myod1-type E-box motif footprints increased (1.34x; p = 1.5 × 10−64; Supplementary Fig. S3). Footprint-score heatmaps show the corresponding local changes (Fig. 3h; Supplementary Fig. S3).

## Discussion

This study presents a KDM2B-CxxC-based CUT&Tag workflow for CpG-targeted transcription factor footprinting. Its practical strengths are reproducible enrichment at CpG-dense regions and insertion patterns that support inference of motif-associated occupancy in human and mouse cells. Its CpG-island enrichment and inverse association with reference methylation data are consistent with CxxC biochemistry. CxxC-CUT&Tag signal reliably reflects CpG islands in an unmethylated state, but signal cannot be interpreted as a quantitation of unmethylated CpGs as sequence density, chromatin organization, protein protection and transposition efficiency all influence the readout. An accessibility contribution is mechanistically expected. Zhou et al. [15] showed that nucleosomes are a major barrier to KDM2A binding and that its CXXC domain recognizes CpGs through interaction with linker DNA. This provides a precedent for preferential engagement of exposed unmethylated CpGs in nucleosome-free or linker DNA; Importantly, an accessibility requirement does not make accessibility the principal determinant of regional enrichment; CpG-directed targeting remains distinguishable from ATAC-seq. In mESCs, differences between CxxC-CUT&Tag and ATAC-seq further indicate that CpG-directed recruitment samples a distinct subset of regulatory chromatin. Finally, we show that integrating CxxC-CUT&Tag and MBD2-CUT&Tag signals can potentially provide a more robust estimate of methylation status, but overlap with RRBS calls is still imperfect (Fig. 1c).

The stability of peak signal (Fig. 3g) versus sensitive detection of local depletion patterns (Fig. 3h) is central to the utility of CxxC-CUT&Tag in footprinting transcription factor binding in CpG islands. An obvious limit of the method are limited conclusions about CpG-poor elements or genome-wide TF occupancy outside of CpG islands. Comparison of MAX footprinting and ChIP-seq signal provides orthogonal support for footprinting: motif-associated scores correlate positively with published MAX ChIP-seq signal [13] (Fig. 1h).

Here, we used 250,000 cells per reaction and did not perform an input titration. Lowering input requirements or implementing a single-cell CxxC-CUT&Tag version remain future directions. In summary, KDM2B-CxxC–Tn5 provides a tool for profiling unmethylated CpG-rich regions and footprinting associated transcription factors. Its application to early mESC differentiation highlights its utility to infer gain and losses of transcription factor binding.

## Methods

### Cell culture and mESC differentiation

Human HEK293T cells were grown in DMEM (Gibco, LifeTechnologies 31966047), 10% FBS (Sigma, F7524) in. E14 mESCs were grown in KnockOut DMEM (LifeTechnologies, 10829018), 2 mM alanyl-glutamine (Sigma, G8541), 100 µM non-essential amino acids (Sigma, M7145), 15% fetal bovine serum (FBS) (Sigma, F7524), Leukemia Inhibitory Factor (LIF) (Millipore, ESG1107), 1 µM PD0325901 (Sigma-Aldrich, PZ0162) MEK inhibitor and 3 µM CHIR99021 (Sigma-Aldrich, SML1046) GSK-3 inhibitor. Human and mouse cell lines were cultured in a humidified incubator at 37 °C and 5% CO2. Differentiation was induced by removing LIF and the two inhibitors from the medium for 4 days. HEK293T and E14 cells were tested negative for mycoplasma at routine checks.

### Cloning and purification of CxxC-Tn5 and MBD-Tn5

The 69 amino-acid MBD domain of human MBD2 (UniProt Q9UBB5, aa 145–213; codon optimized and synthesized by Twist Bioscience) and the 151 amino-acid CxxC-PHD domain of human KDM2B (UniProt Q8NHM5, aa 600–750, subcloned from Addgene #49216, a gift from Professor Rob Klose;) were cloned into pA-Tn5 in place of protein A. The constructs included an N-terminal 6xHis-tag at the N-terminus for purification.

*Escherichia coli* BL21 (DE3) T1R pRARE2 bacteria were transformed with CxxC-Tn5 and MBD-Tn5. The cells were cultivated in Terrific Broth medium. Isopropyl-β-D-1-thiogalactopyranoside (IPTG) was added for the induction of protein expression. Clarified lysates were purified on an ÄKTA Xpress system by immobilized metal affinity chromatography (5 mL HisTrap HP), followed by size-exclusion chromatography (HiLoad 16/60 Superdex 200; both columns GE Healthcare) in 50 mM HEPES, 500 mM NaCl, 10% glycerol, 0.1 mM EDTA, 0.1% Triton X-100, 1 mM DTT, pH 7.2. Ten percent glycerol was added as the storage buffer. Protein was aliquoted in 200 µl tubes and stored at −80 °C.The final concentrations of MBD-Tn5 (molecular mass 64,010 Da) and CxxC-Tn5 (72,887 Da) were 2.2 mg/ml and 0.8 mg/ml, respectively. Purified protein preparations were assessed by SDS-PAGE using 4 µg of each protein.

### CxxC-Tn5 and MBD-Tn5 assembly

Oligonucleotides MEA and MEB were each annealed with ME-Rev (200 µM each) at 95 °C for 5 min in a thermal cycler (Thermo Fisher Scientific) and cooled to 20 °C at 0.1 °C/s. For MBD-Tn5, 100 µl of protein was assembled with 4 µl each of 100 µM MEA and MEB and used at a 1:100 dilution; for CxxC-Tn5, 100 µl of protein was assembled with 1.5 µl each of 100 µM MEA and MEB and used at a 1:50 dilution. Each assembly was incubated at room temperature for 1 h before use.

### Binding MBD-Tn5 and CxxC-Tn5 to DNA and tagmentation

For each reaction, 250,000 cells were washed once with PBS and once with Wash Buffer (50 mM HEPES, pH 7.5, 150 mM NaCl and 0.5 mM spermidine), pelleting at 600 × g. Cells were incubated with assembled CxxC-Tn5 (1:50) or MBD2-Tn5 (1:100) in Low-Salt or High-Salt Buffer, with rotation at 4 °C for 16 h. Low-Salt and High-Salt Buffers contained 150 and 300 mM NaCl, respectively, and otherwise contained 50 mM HEPES (pH 7.5), 0.5 mM spermidine, 0.01% NP-40, 0.01% digitonin, 1% BSA and protease inhibitor. Cells were washed three times with High-Salt Buffer, pelleting at 600 × g. Tagmentation was performed at 37 °C for 1 h with shaking at 800 rpm in Tagmentation Buffer (50 mM HEPES, pH 7.5, 300 mM NaCl, 0.5 mM spermidine, 0.01% NP-40, 0.05% digitonin, 10 mM MgCl₂, 1% BSA and protease inhibitor). Tagmented DNA was purified with the DNA Clean & Concentrator-5 kit (Zymo Research, D4014).

### Histone modification and KDM2A CUT&Tag

CUT&Tag was performed on 250,000 mouse embryonic stem cells per reaction. Cells were washed in Wash Buffer and incubated overnight at 4 °C with rotation with one of the following primary antibodies at 1:100: H3K4me3 (Millipore, 04-745; clone MC315), H3K27ac (Active Motif, 39133) or KDM2A (Abcam, ab191387; clone EPR18602). Primary antibodies were diluted in Wash Buffer supplemented with 1% BSA, 2 mM EDTA and 0.05% digitonin. Cells were washed three times in Dig-Wash Buffer (Wash Buffer supplemented with 1% BSA and 0.05% digitonin), incubated for 1 h at room temperature with rotation with guinea pig anti-rabbit IgG (Antibodies-Online, ABIN101961; 1:100), and washed three more times in Dig-Wash Buffer. pA-Tn5 was by mixing 100 µL of protein stock with 8 µL each of annealed MEA and MEB and incubating for 1 h at room temperature. Cells were incubated with preassembled pA-Tn5 (1:200) for 1 h at room temperature with rotation in Tn5 Binding Buffer (50 mM HEPES, pH 7.5, 300 mM NaCl, 0.5 mM spermidine, 0.01% NP-40, 0.05% digitonin, 1% BSA and protease inhibitor). Cells were washed three times with Tn5 Binding Buffer to remove unbound pA-Tn5, pelleting at 600 × g for 4 min at 4 °C, before tagmentation at 37 °C for 1 h with shaking at 800 rpm in Tagmentation Buffer.

### DNA extraction and library preparation

DNA extraction was performed with DNA Clean & Concentrator-5 kit (Zymo Research, D4014) following the manufacturer’s instructions. Genomic DNA was eluted in 20 µl water. Tagmented DNA was amplified in a thermocycler using NEBNext 2× Master Mix, 10 µM universal i5 primer and 10 µM barcoded i7 primer. This protocol was used for the thermal cycler: 1-72 °C for 5 min (gap filling), 2-98 °C for 30 sec, 3-98 °C for 10 sec, 4-63 °C for 10 sec, 5-repeat steps 3 and 4, 13 times, 6-72°C for 1 min, 7-hold at 4 °C. DNA was then cleaned up using AMPure XP beads. Briefly 1.1x slurry beads were mixed with DNA and washed twice with 80% ethanol. DNA was eluted from the beads with water. The quantity of DNA was measured with Qubit 1X dsDNA HS kit (ThermoFisher Scientific) and its quality was analyzed with Agilent High Sensitivity DNA kit (Agilent).

### Sequencing and primary data processing

Libraries were sequenced on an Illumina NextSeq 2000 (paired-end, 72 + 58 nt). Read quality was assessed with FastQC. Paired-end reads were aligned with Bowtie 2 [17] (--fast) to the human (GRCh38/hg38) or mouse (GRCm39/mm39) reference genome using the cutntag Snakemake workflow (https://github.com/cnluzon/cutntag). Duplicates were removed with Picard MarkDuplicates and reads overlapping ENCODE exclusion regions [18] were discarded with bedtools [19]. Coverage tracks normalized to 1× genome coverage (RPGC, 1-bp bins, fragments extended) were generated with deepTools bamCoverage [20] and peaks were called per sample with MACS3 callpeak -f BAMPE [21]; for HEK293T, peaks present in both replicates of a condition were used. Uniquely mapping reads (MAPQ ≥ 20) were used for TOBIAS footprinting.

### Data analysis and visualization

#### Genome Browser Views

Genome browser views were drawn in IGV [22] from the RPGC bigWigs, peak files, CpG islands and RefSeq curated gene models (UCSC ncbiRefSeqCurated).

#### Average Plots and Heatmaps

Downstream analyses were performed in R with the packages rtracklayer, GenomicRanges, wigglescout and bedscout (https://github.com/cnluzon). Software versions: deepTools 3.5.5, wigglescout 0.21.2 and bedscout 0.0.0.9009 for the analyses; figure panels were redrawn with R 4.3.3, ggplot2 3.5.2, eulerr 7.0.2 and patchwork 1.2.0, and browser views with IGV 2.19.9. CpG islands were taken from the UCSC cpgIslandExt table for hg38 and mm39. Signal over regions (mean RPGC per locus) was computed with wigglescout::bw_loci; heatmaps (locus center ± 2.5 kb, 100-bp bins) with wigglescout::plot_bw_heatmap; and overlaps with bedscout::plot_euler (eulerr).

#### Definition of Peak Categories

For HEK293T, enrichment categories used CxxC-CUT&Tag signal averaged across the two low-salt replicates and the MBD-CUT&Tag signal. Islands were initially labeled dual-enriched when both signals exceeded 10 RPGC, then assigned CxxC-dominant when (CxxC + 1)/(MBD + 1) > 10 or MBD-dominant for the inverse ratio > 10; remaining islands were labeled undetected (an operational residual category, not necessarily zero signal). For the Fig. 1c display, islands with either mean signal ≥10,000 RPGC were excluded. For Fig. 1d, heatmap rows were ordered by low-salt CxxC minus MBD2 signal, with islands exceeding 50 in both window-averaged tracks moved to the bottom. For mESCs, the peak universe used in Fig. 2 is the union of CxxC-CUT&Tag peaks, published mESC ATAC-seq peaks and CpG islands, annotated with CxxC-CUT&Tag, ATAC-seq, CpG density (CpG per bp in 100-bp windows) and bisulfite CpG methylation. For differentiation, the union of mESC and 4-day CxxC-CUT&Tag peaks was used; regions with |log2(fold change)| × mean RPGC > 100 were flagged as changed. Correlations are Spearman unless stated; the partial correlation between CpG density and CxxC-CUT&Tag signal controlling for ATAC-seq signal (Fig. 2) was calculated from the three pairwise Spearman coefficients. For Fig. 3d, log2 fold change was calculated as log2[(4d signal + 1)/(LIF/2i signal + 1)], and mean RPGC was the arithmetic mean of the two signals. Paired two-sided t-tests were used for signal comparisons at matched regions. The differentiation comparison has one library per condition; threshold flags and region- or motif-level tests are not biological-replicate differential evidence.

#### Processing of Published Data

HEK293 ATAC-seq for Fig. 1 and Supplementary Fig. S1 was taken from the 4DN no-treatment control 4DNES694VKB2 [9] (GRCh38, ENCODE ATAC pipeline): the fold-change track 4DNFIJU9H3YV for the browser view and heatmaps (Fig. 1a, 1d), the optimal peak set 4DNFIXKN3IJB (229,948 peaks; 156,878 after filtering peaks with low signal) for the overlap diagrams (Fig. 1b), and read-mate coverage derived from both biological replicates (4DNFI8XQ2M8X, 4DNFIJG7OLQ4), each divided by its measured mean on chr1-22, X and Y, for the coverage fractions and profiles (Fig. 1e and Supplementary Fig. S1). We used HEK293 RRBS data from ENCODE [10] (ENCFF001TMS, ENCSR087IEW), lifted CpG methylation coordinates from hg19 to hg38, and split the displayed CpGs at 50% methylation. MAX ChIP-seq was from GEO GSM8590390 [13] (inducible MAX expression). mESC ATAC-seq was ESC replicate 1 from GSM4766183 [14]. The raw reads were re-aligned to mm39, and coverage and MACS peaks were generated in-house. Reference whole-genome bisulfite sequencing was from E14 mESCs cultured in serum/LIF (GEO GSM1127953) [16] and was lifted from mm9 to mm39. For Fig. 1c, RRBS island methylation was calculated as the coverage-weighted mean of deposited per-site methylation percentages across measured sites overlapping each island (ENCFF001TMS, lifted hg19 to hg38). Six duplicate lifted site coordinates were resolved by retaining the highest-coverage record. No additional depth or minimum-site-count filter was applied. Islands were methylated at >70%, mixed at 30–70% inclusive, or unmethylated at <30%; islands without measurements were labeled no RRBS data.

#### Fraction of Coverage at CpG Islands

For each coverage track, we divided the exact bigWig signal integral within the union of annotated CpG islands by the integral across hg38 chromosomes 1–22, X and Y, treating missing coverage as zero. CxxC-CUT&Tag tracks represent extended-fragment coverage.

#### Recall of the RRBS reference classes

Islands with a coverage-weighted RRBS methylation below 30% or above 70% were used as unmethylated and methylated reference sets; mixed islands and islands without RRBS measurements were excluded. An unmethylated reference island counted as recalled only when it was labeled CxxC-dominant, and a methylated reference island only when it was labeled MBD-dominant; any other signal class counted as not recalled, with all islands of each reference class in the denominator.

#### Transcription Factor Footprinting

TOBIAS [2] was run on deduplicated, uniquely mapped CxxC-CUT&Tag alignments (HEK293T: low-salt replicate 2): ATACorrect was used to correct the Tn5 insertion bias and FootprintScores to compute footprint scores across the consensus peak set (HEK293: union of CxxC-CUT&Tag and MBD-CUT&Tag peaks; mESC: union of mESC and 4-day CxxC-CUT&Tag peaks). BINDetect was run with the JASPAR 2022 ChIP-seq-derived motif collections (human and mouse, respectively) [11] to call bound and unbound motif sites per condition and, for mESC vs 4 days, differential binding scores. Lost footprints were defined as motif sites bound in mESCs and unbound after 4 days (and gained as the reverse) with a footprint score difference ≥ 0.5. Aggregate footprint plots show the mean bias-corrected signal ± 60 bp around motif centers (10-bp running mean, normalized to the flanks), equivalent to TOBIAS PlotAggregate --normalize.

#### Use of Artificial Intelligence (AI)

All primary, exploratory hypothesis-generating analyses were initially coded by the authors without the help of AI. OpenCode agents with University Freiburg’s Coding Models and ChatGPT Sol 6.2 were used to review, refactor and extend the code into the final figure panels. The manuscript was written by the authors without the help of AI and reviewed and validated with OpenCode to cross-check figures, manuscript text and code for consistency.

## Acknowledgements

We thank Dr. Jing Lyu for valuable input into the project. We thank the National Academic Infrastructure for Supercomputing in Sweden (NAISS), funded by the Swedish Research Council through grant agreement no. 2022-06725, and its support teams. Computing resources at UPPMAX were provided under projects NAISS 2023/6-19, NAISS 2023/22-84, SNIC 2022/6-14, and NAISS 2024/22-108. Resources at the PDC Center for High Performance Computing, KTH Royal Institute of Technology, Sweden, were provided under projects NAISS 2025-22-67 and NAISS 2025-6-32. We acknowledge computing infrastructure support from the state of Baden-Württemberg through bwHPC and the German Research Foundation (DFG) through grant INST 35/1597-1 FUGG. We thank the Protein Science Facility (PSF) at Karolinska Institutet/SciLifeLab (http://ki.se/psf) for protein production services. PSF is a node of Protein Production Sweden (PPS) funded by the Swedish Research Council as a national research infrastructure.

## Author contributions

O.F. and S.J.E. designed the study, analyzed the data and wrote the manuscript. O.F. performed the experiments. S.J.E. supervised the project. Both authors approved the final manuscript.

## Data availability

Raw sequencing FASTQ files, processed bigwig coverage and peak files generated in this study were deposited in the NCBI Gene Expression Omnibus under accession GSE358505. Published datasets used here are listed in Methods with their accessions.

## Code availability

Code to reproduce all analysis and figures is available at https://github.com/elsasserlab/CxxCTag.

---

**Supplementary Figure S1.**
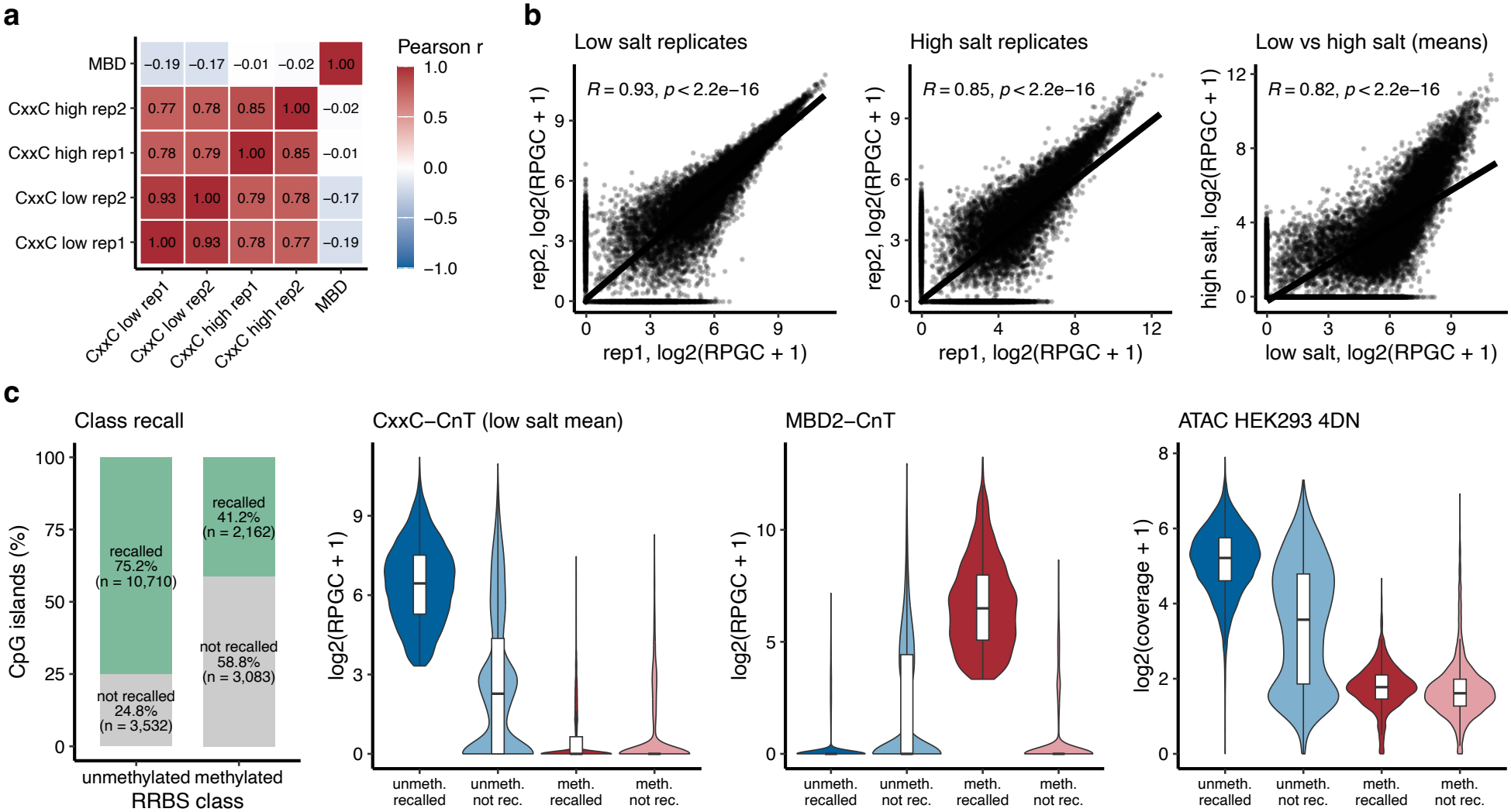
Human CxxC-CUT&Tag library concordance and enrichment-class recall against an RRBS reference. (a) Pairwise Pearson correlations of log2 (mean island signal + 1) across the two low-salt CxxC-CUT&Tag libraries, two high-salt CxxC-CUT&Tag libraries and single MBD2-CUT&Tag library at the CpG islands retained in Fig. 1c. (b) CpG-island level CxxC-CUT&Tag signal comparisons between low-salt libraries (left), high-salt libraries (middle), and low- versus high-salt replicate means (right). Signals are log2-transformed after adding 1; lines show linear fits and annotations report Pearson correlations. (c) Recall of RRBS reference classes by the CUT&Tag enrichment classes defined in Fig. 1c. RRBS-unmethylated islands (<30% coverage-weighted methylation) are recalled only when CxxC-dominant; RRBS-methylated islands (>70%) are recalled only when MBD-dominant. Opposite-dominant, dual-enriched and undetected islands are not recalled. Mixed and no-data RRBS islands are excluded. Stacked bars show recall fractions and island counts: 10,710/14,242 (75.2%) for unmethylated islands and 2,162/5,245 (41.2%) for methylated islands. Adjacent violin plots show CxxC, MBD2 and ATAC signal distributions in the four reference-class/recall groups, on log2(signal + 1) scales. Boxplots within violin plots show median and interquartile range with whiskers extending to observations within 1.5 times the interquartile range. CxxC is the mean of the two low-salt libraries; ATAC is the mean of the two independently genome-mean-normalized 4DN read-coverage tracks.

**Supplementary Figure S2.**
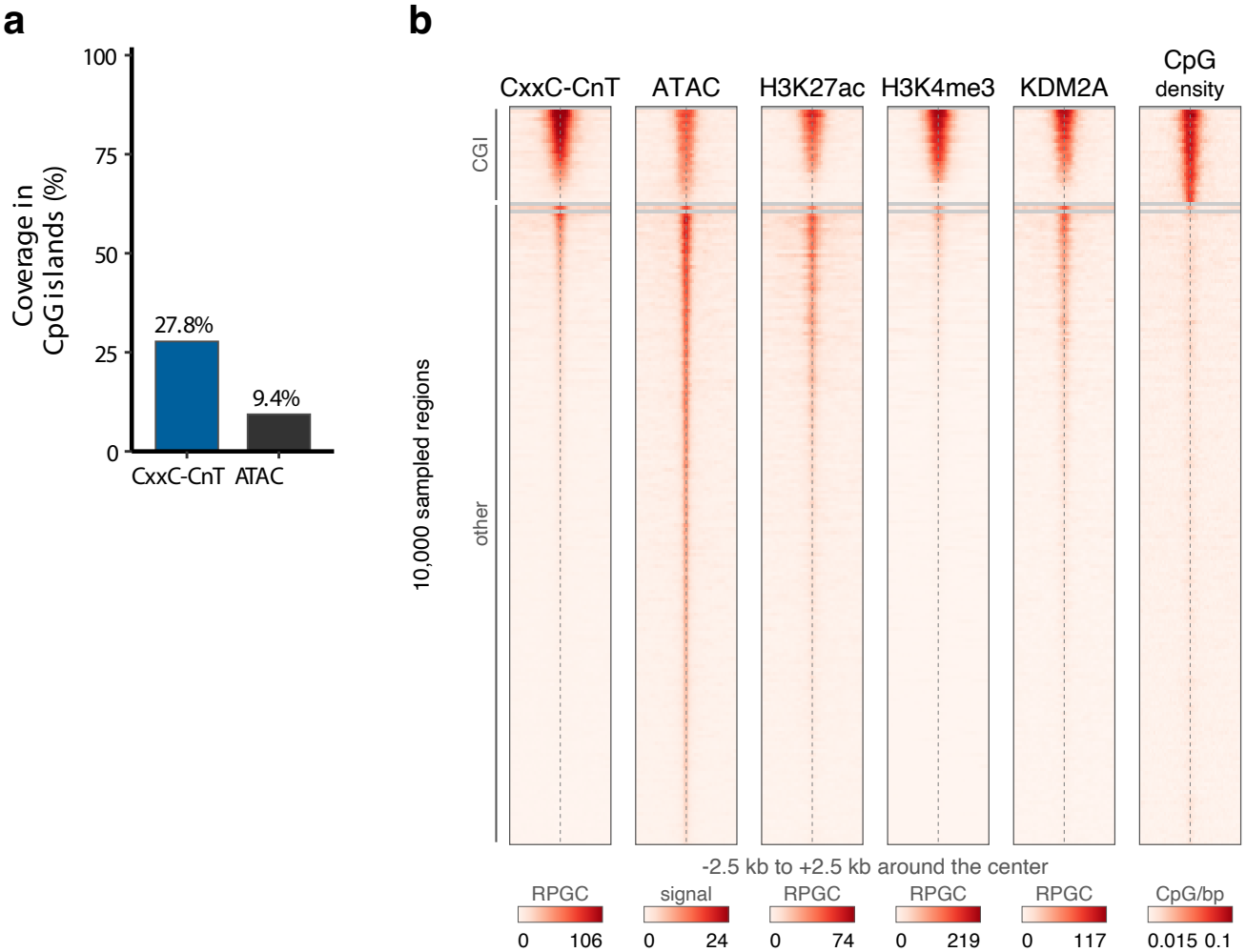
CpG-island concentration of mESC coverage and alternative ordering of chromatin-feature heatmaps. (a) Fraction of integrated coverage within the union of annotated mm39 CpG islands for mESC CxxC-CUT&Tag and ATAC-seq (GSM4766183), calculated as in Fig. 1e. CxxC-CUT&Tag and ATAC fractions are 27.75% and 9.36%, respectively. Each bar represents one coverage track; (b) The same six tracks as Fig. 2c and d, reordered according to CpG-island overlap (island-overlapping regions at the top) and then combined CxxC and ATAC signal. Heatmaps show CxxC-CUT&Tag, ATAC-seq, H3K27ac, H3K4me3, KDM2A and CpG density over ±2.5 kb around region centers.

**Supplementary Figure S3.**
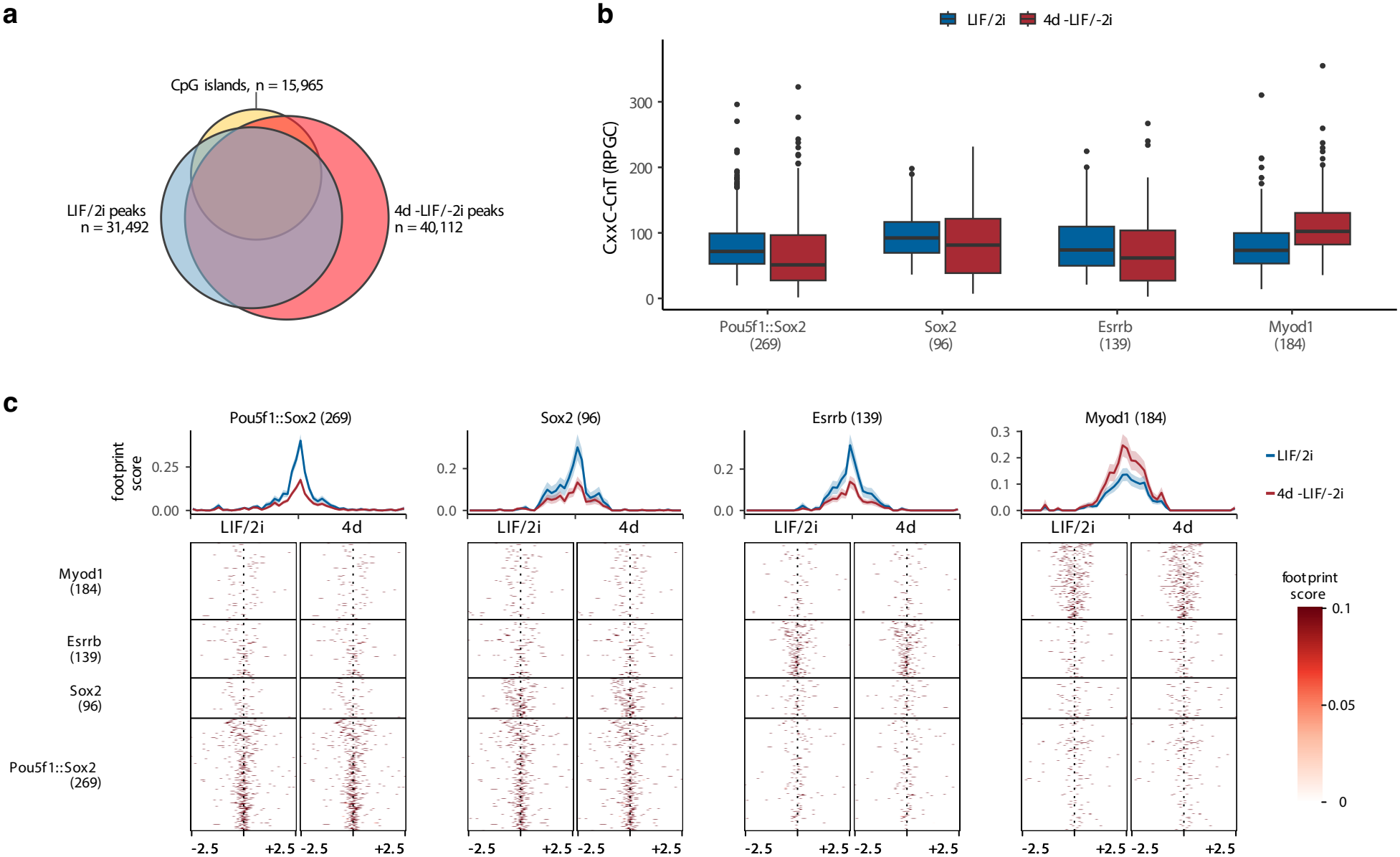
Regional CxxC enrichment and raw motif-associated footprint scores during mESC differentiation. (a) Overlap of CxxC-CUT&Tag peaks from LIF/2i and 4d −LIF/−2i with annotated mm39 CpG islands. Circle areas are proportional to the numbers of merged regions; labels give the size of each input set. (b) Distributions of mean CxxC-CUT&Tag signal per region in the two conditions, grouped by the lost/gained motif assignments used in Fig. 3g and h. Group sizes are 269 Pou5f1::Sox2, 96 Sox2, 139 Esrrb and 184 Myod1 regions. Boxes indicate medians and interquartile ranges; whiskers extend to observations within 1.5 times the interquartile range; outliers are plotted separately. (c) Paired raw TOBIAS footprint-score heatmaps for Pou5f1::Sox2, Sox2, Esrrb and Myod1, comparing LIF/2i and 4d −LIF/−2i over the same 688 regions and row ordering used in Fig. 3g and h. The score color scale is capped at 0.1. Each motif’s paired heatmaps display all 688 regions, whereas its overlaid average profiles use only the corresponding assigned region subset (counts as in b). Blue, LIF/2i; red, 4d −LIF/−2i; lines, mean scores; ribbons, standard errors across regions. Windows span ±2.5 kb and profiles use 100-bp bins. These raw-score heatmaps complement the differential score heatmaps in Fig. 3h.

## References

1. Buenrostro, J. D., Giresi, P. G., Zaba, L. C., Chang, H. Y. & Greenleaf, W. J. Transposition of native chromatin for fast and sensitive epigenomic profiling of open chromatin, DNA-binding proteins and nucleosome position. Nat. Methods 10, 1213–1218 (2013).

2. Bentsen, M. et al. ATAC-seq footprinting unravels kinetics of transcription factor binding during zygotic genome activation. Nat. Commun. 11, 4267 (2020).

3. Vierstra, J. et al. Global reference mapping of human transcription factor footprints at nucleotide resolution. Nature 583, 729–736 (2020).

4. Li, Z. et al. Identification of transcription factor binding sites using ATAC-seq. Genome Biol. 20, 45 (2019).

5. Kaya-Okur, H. S., et al. CUT&Tag for efficient epigenomic profiling of small samples and single cells. Nat. Commun. 10, 1930 (2019).

6. Blackledge, N. P. et al. CpG islands recruit a histone H3 lysine 36 demethylase. Mol. Cell 38, 179–190 (2010).

7. Farcas, A. M. et al. KDM2B links the Polycomb Repressive Complex 1 (PRC1) to recognition of CpG islands. eLife 1, e00205 (2012).

8. Hu, H. et al. A scalable Tn5-based method for genome-wide DNA methylation profiling in development and disease. Nat. Commun. 17, 6736 (2026).

9. Dekker, J. et al. The 4D nucleome project. Nature 549, 219–226 (2017).

10. ENCODE Project Consortium. An integrated encyclopedia of DNA elements in the human genome. Nature 489, 57–74 (2012).

11. Castro-Mondragon, J. A., et al. JASPAR 2022: the 9th release of the open-access database of transcription factor binding profiles. Nucleic Acids Res. 50, D165–D173 (2022).

12. Blackwood, E. M. & Eisenman, R. N. Max: a helix-loop-helix zipper protein that forms a sequence-specific DNA-binding complex with Myc. Science 251, 1211–1217 (1991).

13. Razavi, R. et al. Extensive binding of poorly characterized human transcription factors to genomic dark matter. Nat. Commun. 17, 7770 (2026).

14. Bauer, M. et al. Chromosome compartments on the inactive X guide TAD formation independently of transcription during X-reactivation. Nat. Commun. 12, 3499 (2021).

15. Zhou, J. C., Blackledge, N. P., Farcas, A. M. & Klose, R. J. Recognition of CpG island chromatin by KDM2A requires direct and specific interaction with linker DNA. Mol. Cell. Biol. 32, 479–489 (2012).

16. Habibi, E. et al. Whole-genome bisulfite sequencing of two distinct interconvertible DNA methylomes of mouse embryonic stem cells. Cell Stem Cell 13, 360–369 (2013).

17. Langmead, B. & Salzberg, S. L. Fast gapped-read alignment with Bowtie 2. Nat. Methods 9, 357–359 (2012).

18. Amemiya, H. M., Kundaje, A. & Boyle, A. P. The ENCODE blacklist: identification of problematic regions of the genome. Sci. Rep. 9, 9354 (2019).

19. Quinlan, A. R. & Hall, I. M. BEDTools: a flexible suite of utilities for comparing genomic features. Bioinformatics 26, 841–842 (2010).

20. Ramirez, F. et al. deepTools2: a next generation web server for deep-sequencing data analysis. Nucleic Acids Res. 44, W160–W165 (2016).

21. Zhang, Y. et al. Model-based analysis of ChIP-Seq (MACS). Genome Biol. 9, R137 (2008).

22. Robinson, J. T., et al. Integrative genomics viewer. Nat. Biotechnol. 29, 24–26 (2011).

